# A defined natural microbiota that protects against amyloid-β toxicity in *C. elegans*

**DOI:** 10.64898/2026.12.20.775541

**Authors:** Laura Freeman, Mireya Vazquez-Prada, Nathan Dennis, Imogen Langley, Antonis Karamelegos, Marina Ezcurra

## Abstract

Amyloid-β (Aβ) proteotoxicity is a central pathological feature of Alzheimer’s disease. Recent evidence suggests that the composition of the microbiota is associated with alterations in Aβ pathology and cognitive decline, but the mechanisms by which commensal microbial communities influence proteotoxicity *in vivo* remain poorly understood. An improved understanding of how host-microbiota interactions shape proteotoxicity could inform microbiota-based strategies to prevent or cure protein aggregation disorders such as Alzheimer’s disease. To address this, we utilised a host-microbiota model system combining a *Caenorhabditis elegans* model of Aβ proteotoxicity with a defined, naturally derived microbial community (DefNatMta) comprising 11 bacterial strains isolated from wild *C. elegans*. Using this system, we show that DefNatMta reduces Aβ-induced proteotoxicity and amyloid plaque burden. DefNatMta feeding alters host expression of genes associated with metabolism and immunity and genetic analysis implicates HLH-30/TFEB, a conserved regulator of metabolic adaptation and lysosomal function, in DefNatMta-mediated protection against Aβ proteotoxicity. Our findings are consistent with microbial community state modulating Aβ proteotoxicity *in vivo* through host-mediated pathways.

## Methods

### Bacterial culture and strains

Strains Achromobacter sp. F32 MYb9, Acinetobacter sp. LB BR12338 MYb10, Pseudomonas lurida MYb11, Arthrobacter aurescens MYb27, Microbacterium oxydans MYb45, Bacillus sp. SG20 MYb56, Stenotrophomonas sp. R-41388 MYb57, Ochrobactrum sp. R-26465 MYb71, Leuconostoc pseudomesenteroides MYb83, Chryseobacterium sp. CHNTR56 MYb120 and Pseudomonas tuomuerensis MYb218 (Dirksen et al., 2016) were used to assemble DefNatMta as previously described (Dennis et al., 2025). The strains were grown individually in LB (10 g/l tryptone, 5 g/l yeast extract, 5 g/l NaCl) at 25° C for 72 h to reach stationary phase, before being pooled in equal volumes to form the DefNatMta community. 200 µL aliquots were seeded onto 60 mm NGM plates and allowed to dry at room temperature for three days. E. coli OP50 was grown at 37°C at 180 RPM shaking overnight prior to seeding plates.

### *C. elegans* culture and strains

*C. elegans* were maintained under standard conditions (Brenner, 1974), at 20°C on NGM plates seeded with *Escherichia coli* OP50. All experiments were conducted at 20° C unless otherwise stated. For sterilisation and synchronisation, *C. elegans* were treated with 4M NaOH and 5% sodium hypochlorite solution, followed by aliquoting eggs onto experimental plates. The following strains were used: N2 (wildtype N2 male stock, N2 CGCM), KU25 *pmk-1(km25),* JIN1375 *hlh-30(tm1978)*, *GMC101 dvIs100 [unc-54p::A-beta-1-42::unc-54 3’-UTR + mtl-2p::GFP]*, CL2122 *dvIs15 [mtl-2::GFP]*, JKM7 *Is [myo-3p::Signalpeptide-Abeta(1−42)::hsp-3(IRES)::wrmScarlet-Abeta(1−42)::unc-54(3’UTR) + rps-0p::HygroR]*, *EZC3 pmk-1(km25); dvIs100 [unc-54p::A-beta-1-42::unc-54 3’-UTR + mtl-2p::GFP]*, *EZC4 hlh-30(tm1978); dvIs100 [unc-54p::A-beta-1-42::unc-54 3’-UTR + mtl-2p::GFP]*.

### Aβ-associated paralysis assay

Strains carrying the transgene *dvIs100 punc-54*::Aβ1-42::*unc-54* 3’-UTR; *pmtl-2*::GFP (McColl et al., 2012) were used for this assay. The transgene drives expression of human Aβ1-42 in body-wall muscle, resulting in progressive paralysis following a temperature shift from 20°C to 25°C at the L4 stage. The proportion of paralysed animals was recorded daily, at approximately the same time each day. Paralysed nematodes were classified as being incapable of forward and backward movement when prodded but still alive i.e., moving nose or tail, feeding or laying eggs. A minimum of three independent trials were conducted. 30-120 animals were used per condition.

### Swimming assays

Swimming analysis was performed by transferring 10-15 animals into 120 µL droplets of M9. Animals were allowed to acclimatise for 60 seconds. Motility was recorded using the MBF Biosciences Worm Lab Imaging System. One-minute videos were acquired to record the number of thrashes over the duration of the 60 second period. A thrash was defined as the movement of the head away from the worm’s vertical axis. 10-15 animals were used per condition and experiment.

### Amytracker staining and imaging

The method was adapted from a BODIPY staining protocol (Ezcurra et al., 2018). Briefly, animals were washed twice by transferring them successively into two droplets of M9 using an eyelash pick and transferred to a drop of 2% paraformaldehyde solution for 15 minutes. Animals were then freeze-thawed three times at -80°C/room temperature (RT), followed by three careful washes by transferring them into successive M9 droplets. Animals were incubated in 10 μl of 1 μg/ml Amytracker™ 680 (Ebba Biotech, Sweden) in M9 solution for one hour at RT in darkness. The worms were then washed three more times in M9 droplets and mounted for imaging on 2.5% agarose pads with 6 μl M9 and covered with a coverslip. The slides were refrigerated overnight, followed by imaging (560 nm Exc/580 nm Em) of 1 μm Z-stacks of the head region using an Olympus IX81 microscope equipped with LED pE4000 illumination and an Andor Zyla 4.2 PLUS sCMOS camera. FIJI ImageJ was used for image analysis. Z-stacks were projected into single images which were subsequently thresholded and converted into binary images to identify fluorescent amyloid aggregates. The region of the head anterior to the terminal bulb was drawn around on each accompanying brightfield image and these were transposed onto the binary fluorescent images. Particle number, area, and total percentage coverage were measured for each animal. Percentage coverage values were used for analysis.

### Thioflavin-S staining and imaging

Animals were washed off the culture plates with 5 ml M9 buffer, followed by centrifugation at 2000 rpm for 1 minute. The top 4 mL of the supernatant was removed and the remaining pellet was resuspended and transferred to a 1.5 ml Eppendorf tube, followed by centrifugation at 7,000 rpm for 1 minute. The supernatant was removed, and 1 ml 4% paraformaldehyde in PBS was added, followed by incubation at 4°C for 24 hours. Following fixation, the samples were centrifuged at 7,000 rpm for 1 minute. The supernatant was removed, 1 ml of permeabilization solution (1% Triton X-100, 5% β-mercaptoethanol in 125 mM Tris-HCl at pH 7.0) was added and samples were incubated at 37°C for 24 hours. Samples were then centrifuged at 7,000 rpm for 1 minute, 1 ml 0.125% thioflavin S in 50% ethanol was added, followed by a 2-minute incubation and another round of centrifugation. The animals were destained by washing 3 times in 50% ethanol. Brightfield and fluorescent images were obtained using a Leica DMR-XA microscope. Thioflavin S-stained plaques in the head, anterior to the terminal pharyngeal bulb, were counted by visual inspection of all focal planes. Two biological replicates were performed. 10 to 15 worms were used per condition.

### JKM7 imaging

JKM7 animals maintained on DefNatMta or *E. coli* OP50 were imaged on days 1 and 4 of adulthood using an Olympus widefield fluorescence microscope with a 10x objective. For each independent experimental repeat, 15 animals were imaged per time point and condition. Brightfield images were acquired with an exposure time of 0.3 ms and 2× binning, ensuring that the region from the head to the vulva was in focus. Fluorescence Z-stacks were subsequently acquired at 1 µm intervals through the animal using an RFP_580 filter set (excitation 560 nm, emission 580 nm), with an exposure time of 400 ms and 2× binning.

### Heat and UV inactivation of bacteria

Three-day old DefNatMta plates and two-day old *E. coli* OP50 plates were UV killed in a 254 nm UV oven (UVITEC Cambridge) for 45 minutes at 8.83 J. The bacterial lawns were scraped into 15 ml falcon tubes using a flame-sterilised metal loop. The plates were then washed with 1X PBS to collect remaining bacteria, and the liquid was added to the tubes. The contents of the tubes were transferred to a 50 ml Duran and made up to 20 ml with 1X PBS, autoclaved twice at 126°C for 15 minutes and transferred back to falcon tubes to be centrifuged at 3,500 rpm for two minutes. The supernatant was discarded to leave enough to resuspend the pellet. 200 μL was pipetted onto each seeded *E. coli* OP50 plate and dried overnight.

### Cell-free media from bacterial cultures

Ten 9 cm plates were seeded with 500 µl DefNatMta or *E. coli* OP50 culture and dried at RT for three and two days respectively. Once dried, the plates were scraped into a 15 ml falcon tube with a flame-sterilised metal loop. Any remaining bacteria was washed off the plates with 1X PBS and added to the tube. Following vortexing and aspiration, the tubes were centrifuged for 20 minutes at 3500 rpm. The supernatant was transferred into a new tube for an additional 20-minute centrifugation at 3500 rpm. The resulting supernatant was the cell free media (CFM). The CFM underwent two filtration steps, first using a 0.45 µm filter and then a 0.2 µm filter. 200 µl CFM was added to 6 cm plates seeded with 200 µl OP50 culture and left at RT to dry overnight.

### RNA sequencing

Populations of 300-600 day 1 adult animals were collected in RNase-free centrifuge tubes and washed three times with M9. Samples were re-suspended in 500 µL TRIzol^TM^ (Invitrogen) and subjected to 10 freeze-thaw cycles at -80 °C / 37 °C, with each cycle followed by a 30 second vortex. Samples were treated with 125 µL bromo-3-chloropropane and centrifuged at 13700 x g for 10 minutes at 4 ^◦^C. The clear upper layers were carefully transferred to fresh RNase-free centrifuge tubes and RNA extracted using an RNeasy RNA Extraction Kit (QIAGEN) in accordance with the manufacturer’s instructions. RNA eluates were collected with 35 µL of RNAse free water and stored at -20 °C prior to sequencing. RNA yield and purity were analysed using a NanoDrop spectrophotometer (Thermo Fisher). RNA samples were sent to Glasgow Polyomics for sequencing. RNA libraries were prepared for sequencing using the Illumina Reverse Stranded mRNA library preparation method with poly(A) selection. Sequencing was performed on an Illumina TruSeq 2000 sequencer with paired-end reads of 75 bp, averaging over 30 million reads per sample. All data processing procedures were conducted using Galaxy V. 24.1.0. Adapter trimming and filtering of low quality (*<* 30) and short reads (*<* 35 bp) were performed with fastp (Chen et al., 2018). Trimmed reads were mapped to the *C. elegans* genome (WBCel235) using RNA STAR with default settings (Dobin et al., 2013). Read counts were extracted using featureCounts with default settings. Differential expression analysis was performed using DESeq2 v. 1.48.1 (Love et al., 2014), comparing DefNatMta-treated animals with age-matched *E. coli* OP50-treated controls. Genes with log_2_ fold-changes (LFCs) *<* −0.6 or *>* 0.6 and FDR-adjusted p-values *<* 0.05 were considered differentially expressed (DE).

### Generation of double-mutant strains

Double-mutant strains were generated by standard genetic crosses. Homozygosity of the *pmk-1(km25)* and *hlh-30(tm1978)* deletion alleles and the presence of human Aβ_1-42_ was confirmed by single worm PCR genotyping.

### Statistical analysis

Statistical analysis was performed using GraphPad Prism 10 and R v. 4.3.3.

Aβ-associated paralysis time courses were analysed by two-way ANOVA with post hoc Tukey’s multiple comparisons test. Paralysis measured at individual time points (day 2 of adulthood) and cumulative paralysis burden, calculated as the area under the curve (AUC), were analysed using one-way ANOVA with Tukey’s multiple comparisons test for comparisons involving three or more groups. Welch’s t-test was used to compare cumulative paralysis burden between two groups. Swimming assays were analysed using two-way ANOVA with post hoc Tukey’s multiple comparisons test. Plaque burden and plaque size measured at a single time point were analysed using Welch’s t-test. Time-course experiments were analysed using two-way ANOVA followed by Tukey’s multiple comparisons test. Functional enrichment analysis of differentially expressed genes was performed using WormCat (Holdorf et al., 2020), with Fisher’s exact tests and Bonferroni correction for multiple comparisons.

## Introduction

The accumulation of misfolded amyloid-β (Aβ) is a central pathological feature of Alzheimer’s disease, contributing to neuronal dysfunction and neurodegeneration (Hampel et al., 2021). Although a large body of work has focused on identifying host-intrinsic factors that influence its production, aggregation and toxicity, less is known about how extrinsic biological factors, including the gut microbiota, shape amyloid-β proteotoxicity *in vivo* (Hampel et al., 2021). The gut microbiota forms a complex ecosystem that influences host physiology across diverse taxa, shaping development, metabolism, and immune homeostasis (Ronan et al., 2021; Hou et al., 2022; Fujisaka et al., 2023). Beyond their roles in digestion, gut microbes produce a wide range of bioactive molecules that can modulate host signalling pathways, stress responses, and metabolism, with effects that range from beneficial to deleterious (Hou et al., 2022). Consequently, alterations in microbiota composition can lead to changes in metabolic and physiological functions, disease susceptibility, and long-term impacts on health (Sommer and Bäckhed, 2013; Kundu et al., 2017; Nagpal et al., 2018; Ghosh et al., 2022). Correlative studies have identified associations between Alzheimer’s disease pathology and alterations in the human gut microbiota, raising the possibility that bacterial factors may influence Aβ toxicity (Vogt et al., 2017; Kumari et al., 2025; Oso et al., 2026). Moving beyond association, evidence from mammalian models indicates that the microbiota can causally influence Aβ pathology. For example, germ-free APP/PS1 and 5xFAD mice exhibit reduced cerebral Aβ burden and specific bacterial taxa have been implicated in regulating immune-mediated amyloid-β clearance (Minter et al., 2016; Harach et al., 2017; Mezö et al., 2020; Wasén et al., 2024). Proposed mechanisms include microbiota-driven modulation of host immune responses and lipid homeostasis, as well as production of bacterial metabolites or peptides that influence Aβ aggregation or clearance (Walker et al., 2022, 2024). Nevertheless, the pathways through which microbial communities shape Aβ proteotoxicity *in vivo* remain poorly understood.

To better understand how microbial communities influence Aβ aggregation and toxicity, experimental systems are needed that enable controlled microbial composition and functional readouts *in vivo*. The use of simple animal models, e.g. invertebrates with low diversity microbiotas, offers cost- and time-efficient approaches for fundamental discoveries of host-microbiota interactions (Douglas, 2019). *Caenorhabditis elegans* is a simple, tractable model organism that offers informative and cost-effective routes for fundamental discoveries in biology. *C. elegans* is a bacterivore in which bacteria can serve both as food and microbiota, enabling precise manipulation of microbial exposure under controlled conditions (Cabreiro and Gems, 2013; Backes et al., 2021). To study how microbial communities affect host health, while minimising the variability associated with natural, undefined microbial communities, we recently developed a novel *C. elegans* host-microbiota model featuring a defined, naturally-derived 11-member bacterial community (DefNatMta). DefNatMta reduces proteotoxicity in a *C. elegans* model expressing human Aβ_1-42_ in body-wall muscle without altering Aβ transcript levels (Dennis et al., 2025), providing an experimental system to study how a defined microbial community affects Aβ toxicity in its natural host.

Here we show that DefNatMta reduces Aβ-induced proteotoxicity across independent Aβ models and decreases amyloid plaque burden. DefNatMta-mediated protection is associated with broad transcriptional remodelling of host stress-response, immune, and lipid metabolism pathways, is only partially recapitulated by inactivated bacterial cells, and requires live bacteria for full effect. Furthermore, genetic analysis implicates host HLH-30/TFEB signalling in DefNatMta-mediated protection, suggesting a host pathway through which a natural microbial community modulates Aβ proteotoxicity *in vivo*.

## Results

### DefNatMta protects against amyloid-β toxicity and plaque aggregation

In a recent study we showed that DefNatMta mitigates proteotoxicity in *C. elegans* using the strain GMC101, which carries the transgene *dvIs100 [unc-54p::A*β*-1-42::unc-54 3’-UTR + mtl-2p::GFP]*, expressing human Aβ_1-42_ in body-wall muscle (Dennis et al., 2025). Aβ proteotoxicity in this model is induced by a temperature shift from 20°C to 25°C at the L4 stage, leading to muscle dysfunction and progressive paralysis (McColl et al., 2012) (**Figure 1A**). DefNatMta reduces age-related paralysis (two-way ANOVA; significant age x diet interaction, F_(2, 8)_ = 48.62; *p* < 0.0001; **Figure 1B**) and increases swimming frequency (two-way ANOVA; significant age x diet interaction, F_(2, 227)_ = 13.88; *p* < 0.0001; **Figure 1C**), two complementary measures of body-wall muscle function during proteotoxic stress, without altering expression levels of Aβ (Dennis et al., 2025). The largest differences in paralysis between treatments were observed on day 2 of adulthood, when paralysis reached 91.3% in OP50-fed animals compared with 14.5% in DefNatMta-fed animals. In contrast, the largest differences in swimming frequency occurred on day 1 of adulthood, with rates of 30 thrashes/30sec in OP50-fed animals compared with 92 thrashes/30 sec in DefNatMta-fed animals. To quantify the cumulative burden of proteotoxicity across adulthood, we calculated the area under the paralysis curve (AUC) for each biological replicate. DefNatMta exposure significantly reduced paralysis burden compared with OP50-fed controls (Welch’s t-test, *p* = 0.0006; **Figure 1D**). Based on these findings, we used paralysis on day 2 of adulthood, when differences between treatments were greatest, together with AUC analysis to quantify cumulative paralysis burden, as the primary measures in subsequent paralysis experiments. Taken together, these findings indicate that DefNatMta either reduces the accumulation of Aβ plaques, or increases the host’s tolerance to proteotoxic stress.

To distinguish between these possibilities, we quantified amyloid plaques using the fluorescent amyloid-binding dye Amytracker 680. To assess the specificity of the staining, we fixed, stained and imaged day 2 adult animals of the Aβ-expressing strain GMC101 and the control strain CL2122, which does not express Aβ. Distinct fluorescent puncta were observed in GMC101 animals but not in CL2122 controls, supporting the specificity of the staining for Aβ aggregates (**Figure S1A).** We opted to quantify plaques in the region of the head anterior to the terminal bulb because this region can be consistently defined across individuals. Next, we stained and imaged GMC101 animals grown on either OP50 or DefNatMta (**Figure 1E**). Our analysis revealed a reduction in plaque burden from 2.5% to 0.34% (Welch’s t-test, *p* < 0.001; **Figure 1F**) and plaque area from 0.97 x 10^6^ nm^2^ to 0.52 x10^6^ nm^2^ (Welch’s t-test, *p* < 0.05; **Figure 1G**) but no significant change in plaque number (Welch’s t-test; *p* = 0.25; **Figure 1H**) in animals grown on DefNatMta. Using an alternative amyloid-binding dye, thioflavin S (Rajamohamedsait and Sigurdsson, 2012), we observed a significant reduction in plaque number (Welch’s t-test, *p* = 0.0020; **Figure S1B, C**). Together, these findings support a reduction in Aβ aggregation in DefNatMta-fed animals, although the effects on plaque number differed between the two staining methods.

**Figure 1.**
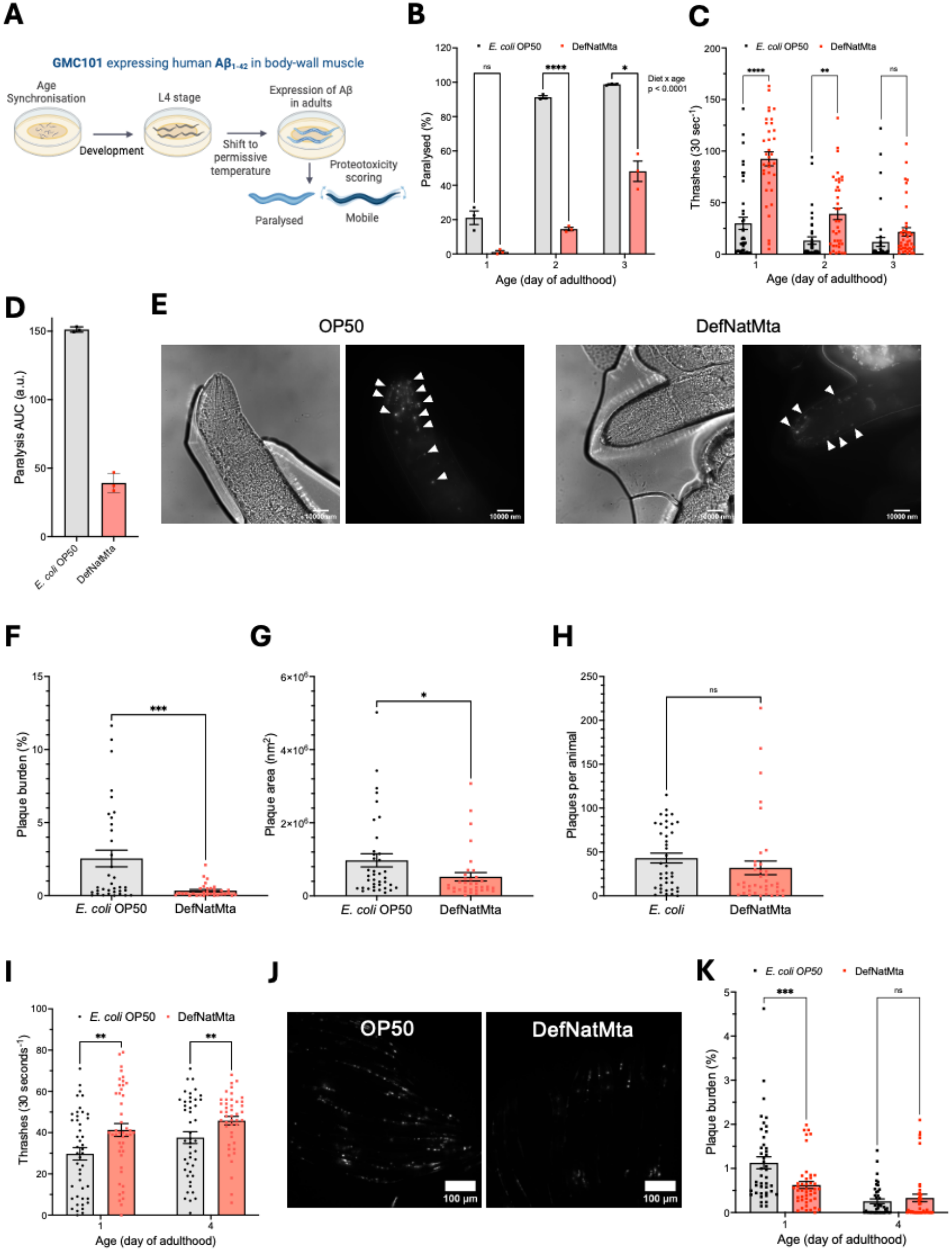
DefNatMta mitigates Aβ-induced proteotoxicity and reduces Aβ plaques. **A)** Schematic of Aβ proteotoxicity model. Aβ proteotoxicity is induced in the GMC101 strain by shifting the animals to 25°C, leading to progressive paralysis, as described by McColl et al. (2012). **B)** Percentage of paralysed GMC101 animals on days 1-3 of adulthood following feeding with OP50 or DefNatMta. N = 3 (120 animals per biological replicate). Data were analysed by two-way ANOVA and post hoc Tukey’s multiple comparisons test. **C)** Swimming rate in GMC101 animals on days 1-3 of adulthood. N = 3 (15 animals per biological replicate). Data were analysed by two-way ANOVA with post hoc Tukey’s multiple comparisons test. **D)** Area under the curve (AUC) analysis of the data shown in (B). Feeding with DefNatMta reduces overall paralysis in GMC101 animals over a three-day period. Data were analysed using Welch’s t-test. **E)** Representative images of the head region of animals stained with Amytracker 680 on day 2 of adulthood. Plaques (white arrow heads) in GMC101 animals fed with OP50 (left) and DefNatMta (right). **F-H)** Quantification of amyloid plaques on day 2 of adulthood in the head region of GMC101 animals maintained on OP50 or DefNatMta following AmyTracker 680 staining. N = 3 biological replicates (data pooled from 40 OP50-fed and 41 DefNatMta-fed animals). **F)** Proportion of the head region covered by amyloid plaques. **G)** Average plaque size. **H)** Number of plaques per animal. Data were analysed using Welch’s t-test. **I)** Thrashing frequency on days 1 and 4 of adulthood in the JKM7 Aβ proteotoxicity model. N = 3 (15 animals per biological replicate). Data were analysed by two-way ANOVA with post hoc Tukey’s multiple comparisons test. **J)** Representative images of the full bodies of JKM7 animals on day 1 of adulthood. Plaques in OP50-fed animals (left) and DefNatMta-fed animals (right). **K)** Proportion of the body anterior to the vulva covered by mScarlet-tagged Aβ plaques on days 1 and 4 of adulthood in JKM7 animals maintained on OP50 or DefNatMta. N = 3 biological replicates (data pooled from 43 OP50-fed and 45 DefNatMta-fed animals). Data were analysed by two-way ANOVA with post hoc Tukey’s multiple comparisons test. Squares represent individual biological replicates in (B, D) and individual animals in (C, F, G, H, I, K). Bars represent means. Error bars indicate SEM. **** *p* < 0.0001; *** *p* < 0.001; ** *p* < 0.01; * *p* < 0.05; ns, *p* > 0.05.

The effects we observed on Aβ proteotoxicity could be specific to the GMC101 strain or extend to other Aβ aggregation models. To distinguish between these possibilities, we assessed another Aβ expressing strain, JKM7 (Gallrein et al., 2021). In this strain, both untagged Aβ_1-42_ and mScarlet-tagged Aβ_1-42_ are expressed in a bicistronic operon under the *myo-3* promoter, allowing fluorescently tagged amyloid plaques to form in the body wall muscle. The expression of this transgene in the JKM7 strain results in reduced motility (thrashing) in liquid (Gallrein et al., 2021). Consequently, thrashing frequency was used as a measure for Aβ proteotoxicity in animals cultured on either bacterial diet. Thrashing was assessed on days 1 and 4 of adulthood by individually transferring animals into M9 buffer and counting the number of thrashes (head movements away from the animals vertical axis) over a 30 second period. We found that DefNatMta-fed JKM7 animals had increased swimming rates compared to OP50-fed controls on days 1 and 4 of adulthood (by 38.9% and 21.8% respectively; **Figure 1I**).

To determine whether protection against Aβ proteotoxicity was accompanied by changes in Aβ aggregation, we quantified mScarlet-tagged Aβ aggregates in JKM7 animals grown on either bacterial diet. Animals were imaged on days 1 and 4 of adulthood using epifluorescence microscopy, followed by image analysis to quantify the percentage of the body anterior to the vulva covered by stained plaques. Our analysis revealed a significant reduction in plaque burden in DefNatMta-fed animals compared to OP50-fed controls on day 1 of adulthood, but not on day 4 (day 1 mean ± SEM: 1.13% ± 0.14% vs. 0.62% ± 0.08%; two-way ANOVA followed by Tukey’s multiple comparisons test, *p* = 0.001; **Figure 1J, K**). Together, these findings show that DefNatMta-mediated protection is not restricted to a single Aβ transgenic background but extends to other Aβ models and is associated with reduced Aβ aggregate burden.

### Live bacterial cells, but not developmental exposure, are required for full protection against Aβ proteotoxicity

To better understand how DefNatMta protects against Aβ proteotoxicity, we next asked whether developmental exposure is required or whether exposure initiated during adulthood is sufficient. This would help establish whether the protective effects of DefNatMta depend on interactions occurring during development or can also be established later in life. When DefNatMta feeding was initiated at the L4 stage, paralysis was still markedly reduced compared with OP50-fed animals. The largest differences between treatments were observed on day 2 of adulthood, when paralysis reached 50.1% in OP50-fed animals compared with 7.2% in animals exposed to DefNatMta throughout life and 7.8% in animals exposed only from the L4 stage onwards. Comparisons at this time point showed that both lifelong and post-developmental DefNatMta exposure significantly reduced paralysis relative to OP50-fed controls (one-way ANOVA, *p* = 0.0034 and *p* = 0.0037, respectively; **Figure 2A**). AUC analysis confirmed these findings. Both lifelong and post-developmental DefNatMta exposure significantly reduced paralysis burden compared with OP50-fed controls (Tukey’s multiple comparisons test, *p* = 0.0008 and *p* = 0.0017, respectively; **Figure 2B**), whereas no difference was observed between the two DefNatMta treatment groups (*p* = 0.8152), indicating that developmental exposure is not required for protection against Aβ proteotoxicity.

**Figure 2.**
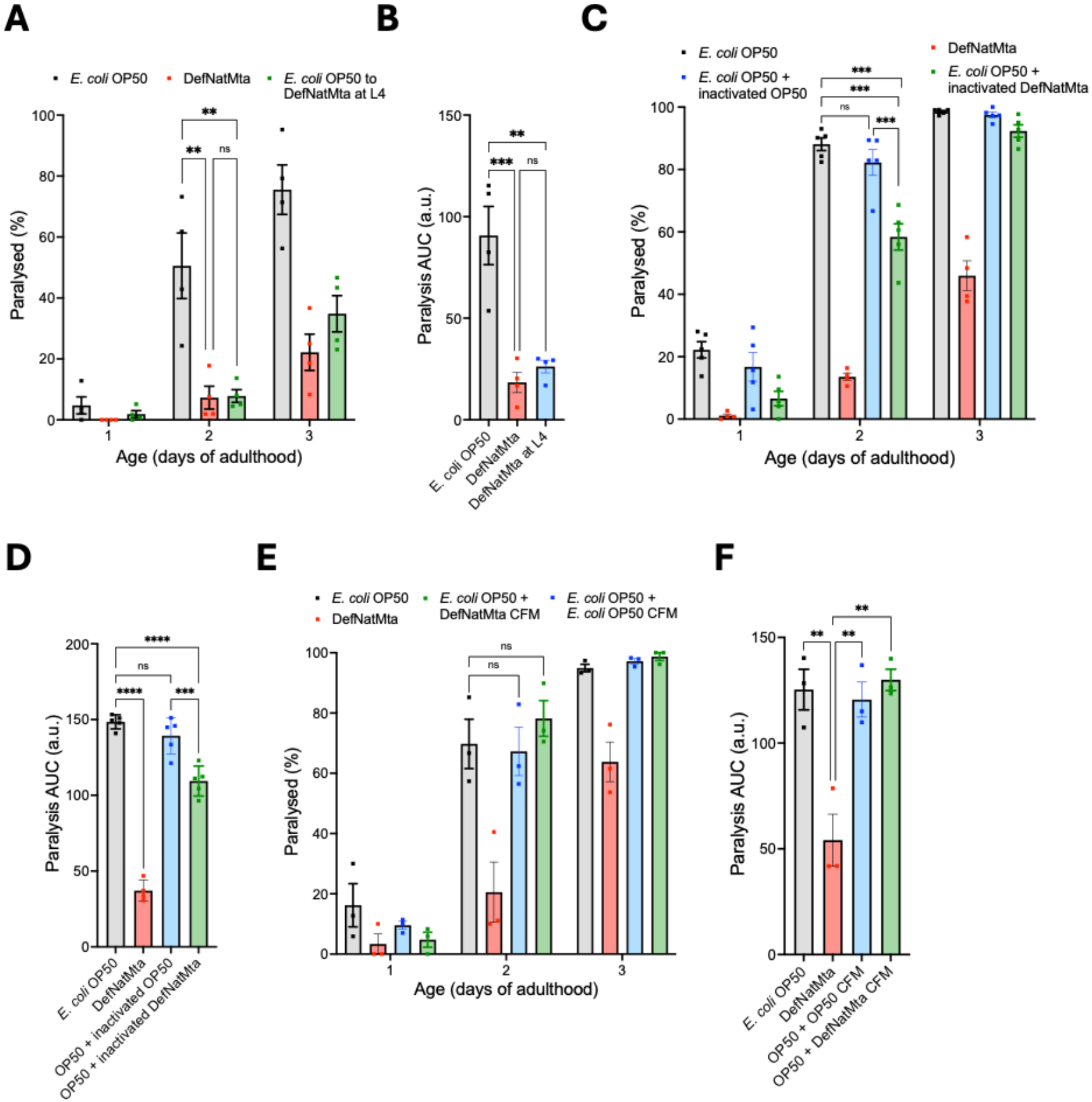
Contributions of post-developmental feeding, inactivated bacteria, and cell free media to DefNatMta-mediated protection. **A)** Percentage of paralysed GMC101 animals on days 1-3 of adulthood following feeding with DefNatMta initiated at the L4 stage. Animals were cultivated with OP50 until L4 stage and then transferred to DefNatMta, and compared to animals fed with OP50 or DefNatMta throughout the experiment. N = 4 biological replicates (120 worms per condition per replicate). Paralysis on day 2 was analysed by one-way ANOVA with post-hoc Tukey’s multiple comparisons test. **B)** Area under the curve (AUC) analysis of the data shown in (A). Post-developmental feeding with DefNatMta reduces overall paralysis burden. Data were analysed by one-way ANOVA with post-hoc Tukey’s multiple comparisons test. **C)** Percentage of paralysed GMC101 animals on days 1-3 of adulthood following supplementation with inactivated DefNatMta or OP50. Animals were maintained on OP50 supplemented with heat- and UV-inactivated DefNatMta or OP50 from hatching. N = 5 biological replicates (120 worms per condition per replicate). Paralysis on day 2 was analysed by one-way ANOVA with post-hoc Tukey’s multiple comparisons test. **D)** AUC analysis of the data shown in (C). Inactivated DefNatMta reduces overall paralysis burden. Data were analysed by one-way ANOVA with post-hoc Tukey’s multiple comparisons test. **E)** Percentage of paralysed GMC101 animals supplemented with cell-free media (CFM) derived from OP50 or DefNatMta onto OP50 lawns. Treatments started from hatching. Paralysis on day 2 was analysed by one-way ANOVA with post-hoc Tukey’s multiple comparisons test. N = 3 biological replicates (30 worms per condition per replicate). **F)** Area under the curve (AUC) analysis of the data shown in (E). Supplementation with CFM from OP50 or DefNatMta does not affect overall paralysis burden. Data were analysed by one-way ANOVA with post-hoc Tukey’s multiple comparisons test. Squares represent individual biological replicates. Bars represent mean. Error bars indicate SEM. **** *p* < 0.0001; *** *p* < 0.001; ** *p* < 0.01; ns, *p* > 0.05.

While some microbiota-mediated health benefits depend on the presence of live bacteria, inactivated microbes, microbial cellular components and secreted microbial products can also modulate host physiology (Krautkramer et al., 2021; Salminen et al., 2021). Since DefNatMta can persist in the *C. elegans* gut (Dennis et al., 2025), we asked whether bacterial components or metabolites are sufficient to protect against Aβ-induced proteotoxicity, or whether DefNatMta must be metabolically active. We first tested if inactivated DefNatMta cells protect against Aβ-induced paralysis. The bacteria were inactivated by irradiating *E. coli* OP50 and DefNatMta bacterial lawns in a UV oven, resuspending them in PBS and then autoclaving them twice at 126°C for 15 minutes per cycle. Because feeding solely with inactivated bacteria resulted in developmental arrest, we supplemented the inactivated bacteria onto NGM plates seeded with *E. coli* OP50 and first examined paralysis on day 2 of adulthood. Animals maintained on live DefNatMta showed the lowest level of paralysis (13.5%), whereas animals cultured on plates supplemented with inactivated DefNatMta exhibited an intermediate phenotype (58.4%), significantly lower than animals supplemented with inactivated OP50 (82.2%) but significantly higher than animals maintained on live DefNatMta (one-way ANOVA with Tukey’s multiple comparisons test, *p* < 0.001 and *p* < 0.0001 respectively; **Figure 2C**). Paralysis in animals supplemented with inactivated OP50 did not differ from that of animals maintained on live OP50 (*p* = 0.59). AUC analysis confirmed these findings. Animals supplemented with inactivated DefNatMta exhibited a significantly lower paralysis burden than animals exposed to inactivated OP50 (Tukey’s multiple comparisons test, *p* = 0.0005; **Figure 2D**), but a significantly greater paralysis burden than animals maintained on live DefNatMta (Tukey’s multiple comparisons test, *p* < 0.0001). No difference in paralysis burden was observed between animals fed live or supplemented with inactivated OP50 (Tukey’s multiple comparisons test, *p* = 0.3986). Together, these results indicate that inactivated DefNatMta retains partial protective activity, but that full protection requires live bacterial cells. Next, we asked if bacterial components secreted from DefNatMta cells alter Aβ-induced paralysis by supplementing *E. coli* OP50 plates with filter-sterilised cell-free material (CFM) resuspended from bacterial lawns grown on NGM plates. DefNatMta CFM did not mitigate proteotoxicity compared to CFM from *E. coli* OP50 on day 2 (one-way ANOVA, *p* = 0.78; **Figure 2E**). Additional AUC analysis revealed no difference in overall paralysis burden between animals supplemented with OP50-derived or DefNatMta-derived CFM compared to OP50 control (Tukey’s multiple comparisons test, *p* = 0.9822, *p* = 0.9836; **Figure 2F**), while remaining significantly greater than in animals maintained on live DefNatMta (Tukey’s multiple comparisons test, *p* < 0.01 for both comparisons; **Figure 2F**). These findings indicate that extracellular factors released into the growth medium are not sufficient to recapitulate the protective effects of DefNatMta against Aβ proteotoxicity. Together, these results show that inactivated DefNatMta cells retain partial protective activity, whereas full protection requires live bacterial cells, and that extracellular factors present in the culture medium are not sufficient to protect against Aβ proteotoxicity.

### DefNatMta alters expression of stress response and lipid metabolism genes

Next, we sought to identify host pathways associated with DefNatMta-mediated protection against Aβ proteotoxicity. We therefore performed RNA sequencing analysis of GMC101 animals maintained on the DefNatMta consortium, using animals maintained on *E. coli* OP50 as controls. Genes with log2 fold-changes (DefNatMta/OP50) greater than 0.6 (upregulated by DefNatMta) or less than -0.6 (downregulated by DefNatMta), with an FDR-corrected p-value less than 0.05, were classified as differentially expressed (DE). DefNatMta feeding induced widespread transcriptional remodelling, with 2,064 genes differentially expressed relative to OP50-fed controls (**Figure 3A, Supplementary Data 1**). To determine the likely physiological impact of these alterations, we subjected each DE gene list, split into upregulated and downregulated genes, to Gene Set Enrichment Analysis (GSEA) using the *C. elegans* specific web-based tool WormCat (Holdorf et al., 2020). A variety of WormCat terms were enriched in the up- and downregulated gene lists (**Figure 3B, Supplementary Data 1**). Terms that were enriched among upregulated genes included stress responses, pathogen responses and lipid metabolic processes, whereas terms that were enriched for downregulated included extracellular material, transmembrane transport, proteolysis and lipid metabolism. These transcriptional changes suggest activation of stress- and immunity-associated programmes together with metabolic remodelling in response to DefNatMta, consistent with GMC101 animals actively sensing and responding to a live microbial community.

**Figure 3.**
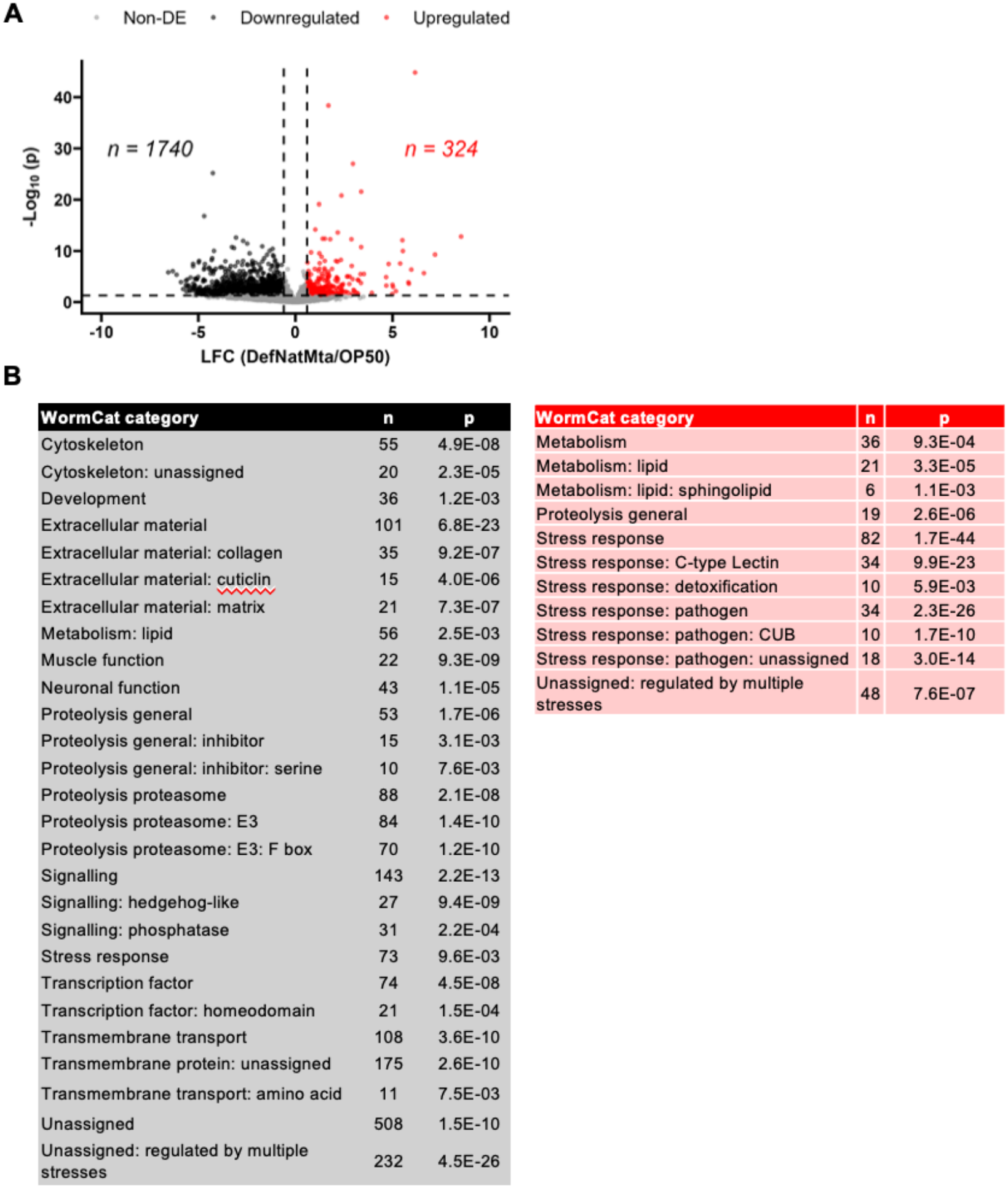
Differential gene expression induced by DefNatMta. **A)** Volcano plot of gene expression of day 1 adult GMC101 animals fed DefNatMta relative to *E. coli* OP50-fed controls. Genes with an FDR-adjusted p-value of less than 0.05 and log2 fold-change (LFC) of less than -0.6 (downregulated; black) or greater than 0.6 (upregulated; red) were considered differentially expressed. N = 5 biological replicates. **B)** WormCat gene set enrichment analysis of differentially expressed genes. Gene sets were split into lists of up-regulated (red) and down-regulated (black) genes prior to analysis. Reported p-values represent the results of Fisher’s Exact tests with Bonferroni multiple comparisons corrections; n values represent the number of DE genes in each category.

### HLH-30/TFEB is implicated in DefNatMta-mediated protection against DefNatMta-mediate Aβ proteotoxicity

Given that DefNatMta alters the expression of genes involved in lipid metabolism, stress responses and innate immunity, we hypothesised that its protective effects are mediated through host signalling pathways regulating these processes. We first investigated the p38 MAPK/PMK-1 pathway, a central regulator that integrates microbial cues with host immune and stress responses in *C. elegans* (Troemel et al., 2006; Shivers et al., 2010; Fletcher et al., 2019). We recently showed that DefNatMta induces activation of p38 MAPK/PMK-1 dependent immune programmes (Dennis et al., *under revision*). To investigate if p38 MAPK/PMK-1 signalling is involved in DefNatMta-mediated protection against Aβ proteotoxicity, we generated a new strain, EZC3, by crossing the *dvIs100* transgene carrying the Aβ transgene with the *pmk-1(km25)* deletion mutant. Consistent with our previous findings, DefNatMta markedly reduced paralysis in the GMC101 parental strain. On day 2 of adulthood, 87.4% of OP50-fed animals were paralysed compared with only 9.9% of DefNatMta-fed animals (*p* = 0.0002). Unexpectedly, loss of *pmk-1* significantly reduced paralysis in OP50-fed animals compared with the parental strain (17.7% versus 87.4%, *p* = 0.0005). Although DefNatMta feeding further reduced day 2 paralysis in the *pmk-1* mutant (17.7% to 0.3%), this difference was not statistically significant at this single time point (*p* = 0.3526; **Figure 4A**). However, analysis of the cumulative paralysis burden by AUC demonstrated a significant reduction in paralysis in DefNatMta-fed *pmk-1* mutants compared with OP50-fed *pmk-1* mutants (Tukey’s multiple-comparisons test, *p* = 0.0005; **Figure 4B**), indicating that DefNatMta retains its protective effect in the absence of p38 MAPK/PMK-1. Together, these findings suggest that p38 MAPK/PMK-1 is not required for DefNatMta-mediated protection against Aβ proteotoxicity and that loss of PMK-1 and DefNatMta feeding may confer protection through distinct mechanisms.

**Figure 4:**
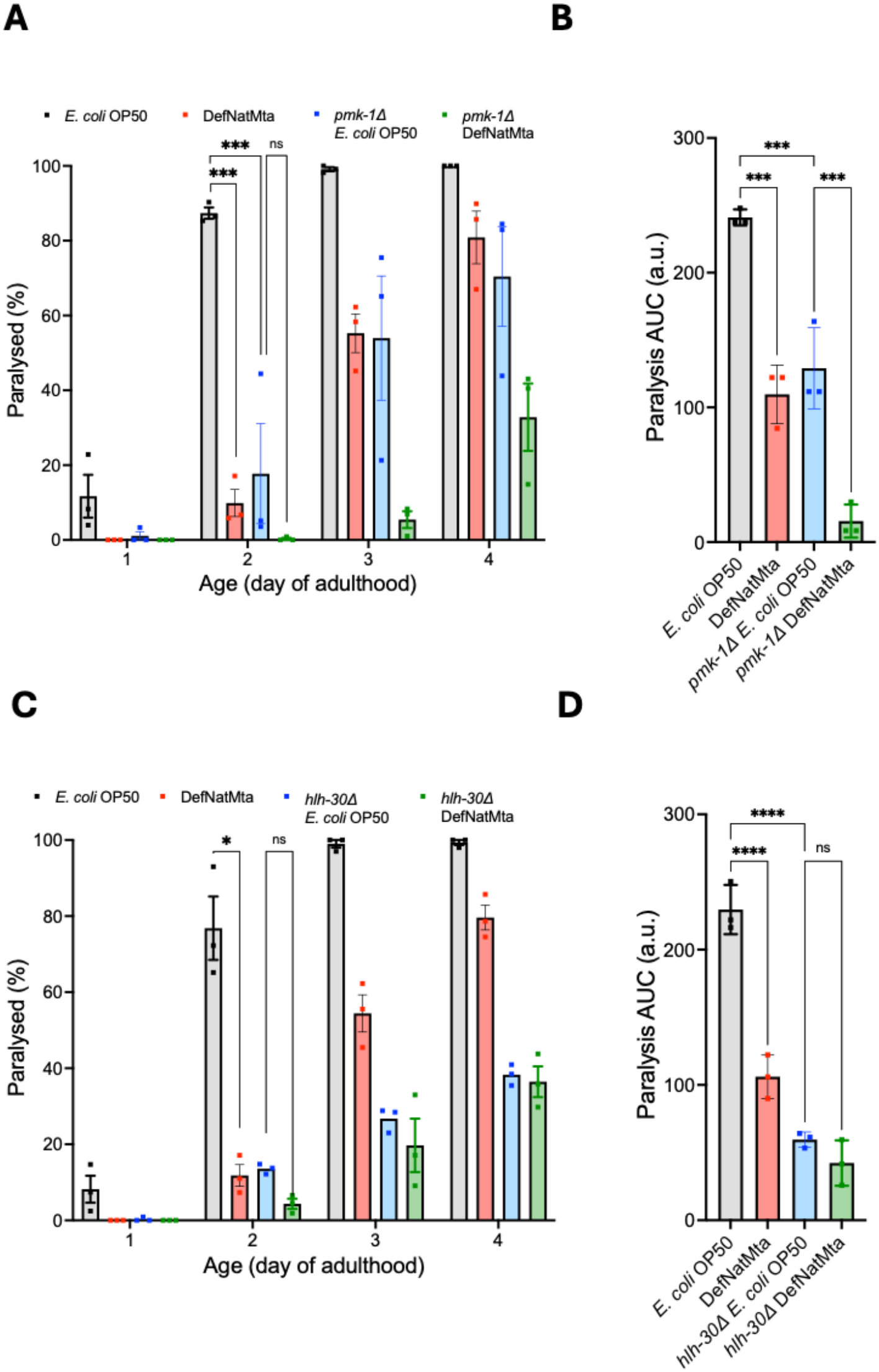
DefNatMta-mediated protection against Aβ proteotoxicity is retained in *pmk-1* mutants but not observed in *hlh-30* mutants. **A)** Percentage of paralysed *dvIs100* and *dvIs100; pmk-1* animals fed with *E. coli* OP50 or DefNatMta. **B)** Area under the curve (AUC) analysis of the data shown in (A). Loss of *pmk-1* reduces overall paralysis burden and DefNatMta further reduces paralysis in the *pmk-1* background. N = 3 (120 worms per condition per replicate). **C**) Percentage of paralysed *dvIs100* and *dvIs100; hlh-30* animals fed with *E. coli* OP50 or DefNatMta. **D**) AUC analysis of the data shown in (C). DefNatMta did not further reduce paralysis burden in the *hlh-30* background. N = 3 (120 worms per condition per replicate). Squares represent individual biological replicates. Bars represent means. Error bars indicate SEM. Statistical analysis of day 2 paralysis and cumulative paralysis burden was performed using one-way ANOVA followed by Tukey’s multiple comparisons test. **** *p* < 0.0001; *** *p* < 0.001; ** *p* < 0.01; * *p* < 0.05; ns, *p* > 0.05.

The finding that DefNatMta-mediated protection was retained in the absence of PMK-1 suggested that this effect is independent of p38 MAPK/PMK-1-dependent immune signalling. Given the extensive transcriptional remodelling of lipid metabolism and proteolysis pathways in DefNatMta-fed animals, together with the reduction in Aβ plaque burden, we next sought to investigate a host regulator that links microbial sensing, metabolic adaptation and protein homeostasis. HLH-30/TFEB represents a particularly interesting candidate as it is a conserved transcriptional regulator that coordinates lysosomal function, lipolysis, β-oxidation, autophagy and cellular responses to metabolic and proteotoxic stress (Lapierre et al., 2013; O’Rourke and Ruvkun, 2013; Settembre et al., 2013; Visvikis et al., 2014; Martina et al., 2016; Pastore et al., 2016; Lin et al., 2024), and has been shown to be activated by bacteria native to the *C. elegans* microbiota (Gonzalez and Irazoqui, 2024). To examine the role of HLH-30 in proteotoxicity, we generated the strain EZC4, which carries *dvIs100* in *hlh-30* loss-of-function background, and conducted the paralysis assays. As observed in *pmk-1* mutants, loss of *hlh-30* reduced Aβ-induced paralysis from 78% to 14% on day 2 relative to *dvIs100* controls in animals fed *E. coli* OP50 (*p* = 0.0269; **Figure 4C**), a level comparable to that observed in *dvIs100* animals fed DefNatMta (12%). Analysis of AUC confirmed these findings. Loss of *hlh-30* reduced Aβ-induced paralysis burden relative to *dvIs100* controls in animals fed OP50 by 74% (Tukey’s multiple comparisons test, *p* < 0.0001; **Figure 4D**). In contrast to *pmk-1* mutants, DefNatMta did not further reduce paralysis burden in *hlh-30* mutants (Tukey’s multiple comparisons test, *p* = 0.528; **Figure 4D**). Thus, although loss of *hlh-30* reduces baseline susceptibility to Aβ proteotoxicity, no significant additional protection was observed upon DefNatMta feeding, suggesting that HLH-30, unlike PMK-1, may contribute to DefNatMta-mediated protection against Aβ proteotoxicity.

Together, our findings demonstrate that DefNatMta reduces Aβ aggregation and proteotoxicity across independent Aβ models and that this protection is only partially recapitulated by inactivated bacterial cells and not transferred by cell-free supernatants. DefNatMta-mediated protection is accompanied by broad transcriptional remodelling of host stress-response, immune, and lipid metabolism pathways. Genetic analysis implicates HLH-30/TFEB, but not PMK-1, signalling in this protective effect, suggesting a potential host pathway through which a defined natural microbiota modulates Aβ proteotoxicity.

## Discussion

How host-microbiota interactions influence Aβ proteotoxicity *in vivo* remains poorly understood, in part because the gut microbiota is highly complex and experimentally difficult to manipulate. Here, we addressed this challenge by combining the genetically tractable model organism *C. elegans* with a defined microbial community derived from the natural *C. elegans* microbiota, DefNatMta. This approach enables controlled interrogation of microbiota-host interactions. Using this system, we show that relative to the standard laboratory diet *E. coli* OP50, DefNatMta reduces Aβ-induced proteotoxicity *in vivo*. We found that DefNatMta reduces proteotoxicity across independent Aβ models, indicating that DefNatMta acts on shared aspects of Aβ toxicity rather than acting on particular transgenic strains. DefNatMta feeding reduced Aβ plaque burden (this study) without affecting Aβ transcript levels (Dennis et al., 2025), indicating that DefNatMta-mediated protection arises downstream of gene expression, for example through effects on aggregation dynamics, clearance or stability of Aβ aggregates.

Our findings provide insight into several of the mechanisms proposed to underlie microbiota-mediated modulation of Aβ proteotoxicity. While inactivated DefNatMta retained partial protective activity, cell-free material derived from DefNatMta cultures did not confer protection under the conditions tested. These findings suggest that bacterial components that retain activity following inactivation contribute to protection, but that additional mechanisms associated with live bacteria are involved. Whether these mechanisms involve the production of bacterial metabolites or other bioactive molecules *in vivo* remains to be established. Transcriptomic analysis revealed DefNatMta-dependent changes in host gene expression associated with lipid metabolism and immune-related pathways, processes that have previously been linked to Aβ aggregation, clearance and toxicity (Chew et al., 2020, 2023). Interestingly, loss of PMK-1, a central regulator of innate immunity, reduced Aβ proteotoxicity, and DefNatMta feeding conferred significant additional protection in the *pmk-1* mutant background. Thus, despite the extensive remodelling of immune-related gene expression, DefNatMta-mediated protection does not require PMK-1-dependent immune signalling. Genetic analysis instead implicated HLH-30/TFEB, a conserved regulator of lysosomal function, autophagy and metabolic adaptation, which was previously shown to improve proteostasis in both mouse and *C. elegans* Aβ models (Xiao et al., 2015; Lin et al., 2024). A possibility is that DefNatMta engages host metabolic and autophagy-lysosome pathways to reduce Aβ aggregation and toxicity. Future studies employing targeted analyses of lipid metabolism, autophagic flux and lysosomal activity will be required to establish the contribution of these processes to microbiota-mediated protection.

Previous studies have shown that individual laboratory and probiotic bacterial strains can modulate Aβ proteotoxicity in *C. elegans* through mechanisms including vitamin B12 production, host lipid metabolism and reduced Aβ accumulation (Lam et al., 2021; Komura et al., 2022; Foster et al., 2024). Mammalian studies similarly implicate the gut microbiota and bacterial metabolites in amyloid pathology, with microbial transfer, bacterial amyloids and short-chain fatty acids influencing Aβ deposition and aggregation (Lundmark et al., 2005; Harach et al., 2017; Fernando et al., 2020; Javed et al., 2020; Jiang et al., 2021).

To our knowledge, no previous studies have examined how defined, naturally derived microbial communities influence proteotoxicity in *C. elegans*. Several defined microbial consortia have been developed for *C. elegans*, including CeMbio (Dirksen et al., 2020) and larger isolate collections such as BIGbiome (Zhang et al., 2021), which like DefNatMta, enable more biologically realistic investigation of host-microbiota interactions. Future studies using these and other natural communities will be important for determining how differences in community composition shape proteotoxicity in the host.

### Limitations of the study

DefNatMta represents a subset of the native microbiota and may not capture its full ecological complexity. Our focus was community effects on Aβ proteotoxicity, and future work will be required to determine potential effects of individual strains within the community. Aβ expression was limited to body-wall muscle, leaving potential effects on neurons or other tissues unexplored. Although DefNatMta did not significantly reduce paralysis burden in *hlh-30* mutants, the reduced baseline susceptibility of these animals to Aβ proteotoxicity may limit our ability to detect additional protective effects.

## Acknowledgements

We acknowledge support from the Biotechnology and Biological Sciences Research Council (BBSRC) through grant BBSRC (BB/V011243/1) awarded to ME and a South Coast Biosciences Doctoral Training Partnership SoCoBio DTP studentship awarded to LF, BBSRC BB/T008768/1. Some strains were provided by the CGC, which is funded by NIH Office of Research Infrastructure Programs (P40 OD010440). JKM7 was a generous gift from Dr Janine Kerstein, Leibniz Institute on Aging, Germany.

## Supplementary Material

**Figure S1.**
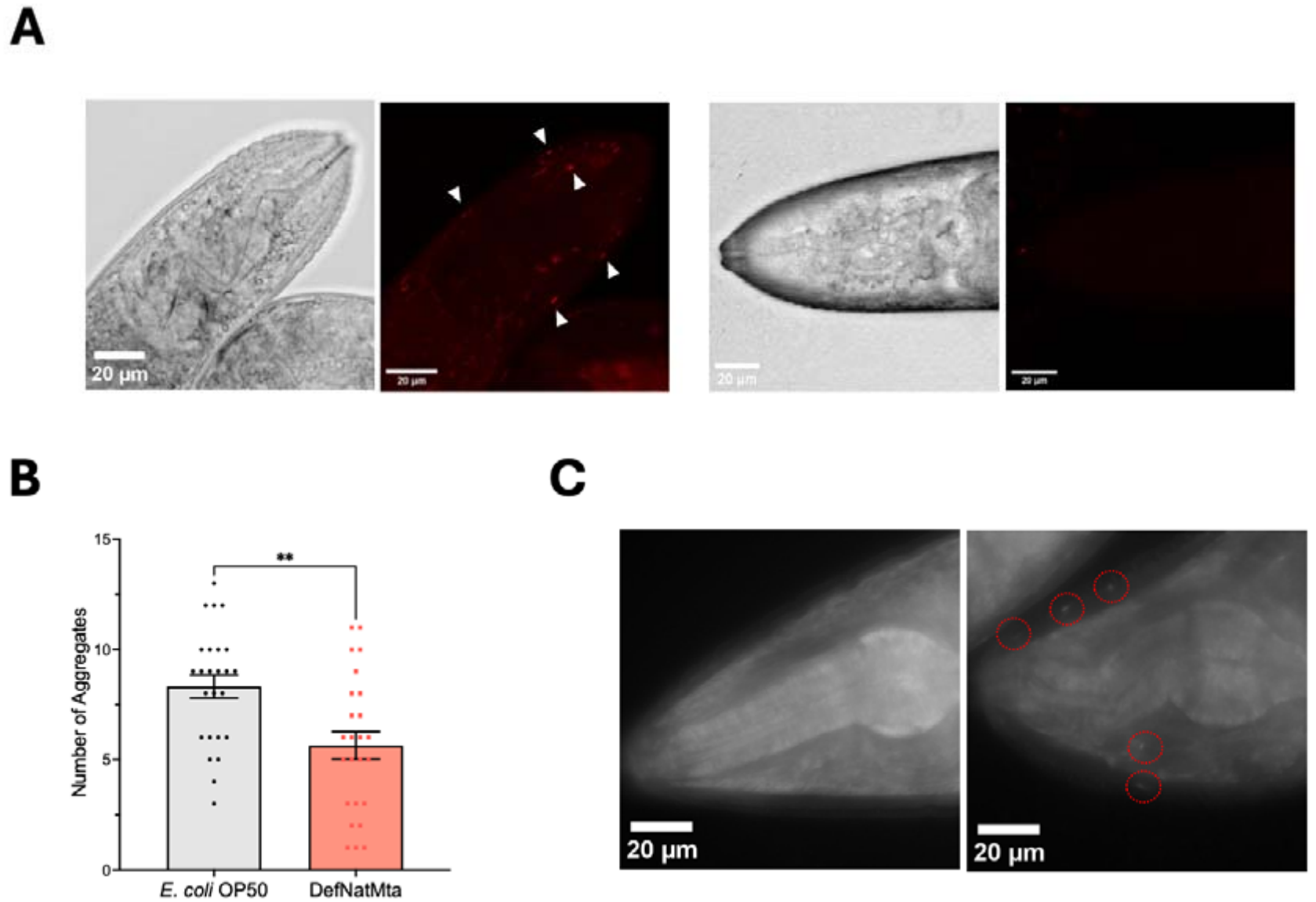
Amyloid plaque staining in GMC101 animals on day 2 of adulthood. **A)** Representative brightfield and fluorescence images of Amytracker 680-stained GMC101 animals expressing Aβ (left) and CL2122 control animals that do not express Aβ (right). White arrowheads indicate amyloid plaques. **B)** Number of thioflavin S-stained plaques in the anterior head region of GMC101 animals fed *E. coli* OP50 or DefNatMta. N = 2 independent biological replicates (10-15 worms per condition per replicate). Dots represent individual animals. ** *p* = 0.0020, unpaired two-tailed t-test with Welch’s correction. **C)** Representative images of thioflavin S-stained CL2122 animals (left) and GMC101 animals (right). Red circles indicate amyloid plaques. Scale bars: 20 µm.

## References

Backes, C., Martinez-Martinez, D., and Cabreiro, F. (2021). C. elegans: A biosensor for host–microbe interactions. Lab Anim. (NY). 50, 127–135. doi: 10.1038/s41684-021-00724-z

Brenner, S. (1974). THE GENETICS OF CAENORHABDITIS ELEGANS. Genetics 77, 71–94. doi: 10.1093/genetics/77.1.71

Cabreiro, F., and Gems, D. (2013). Worms need microbes too: Microbiota, health and aging in caenorhabditis elegans. EMBO Mol. Med. 5, 1300–1310. doi: 10.1002/emmm.201100972

Chew, H., Solomon, V. A., and Fonteh, A. N. (2020). Involvement of Lipids in Alzheimer’s Disease Pathology and Potential Therapies. Front. Physiol. 11, 598. doi: 10.3389/FPHYS.2020.00598

Chew, W., Lim, Y. P., Lim, W. S., Chambers, E. S., Frost, G., Wong, S. H., et al. (2023). Gut-muscle crosstalk. A perspective on influence of microbes on muscle function. Front. Med. (Lausanne). 9. doi: 10.3389/fmed.2022.1065365

Dennis, N., Vazquez-Prada, M., Freeman, L. M., Xue, F., White, L.-J., Karamalegos, A. A., et al. (2025). A microbial community that alters mitochondrial morphology and age-related motor function in C. elegans. iScience 28. doi: 10.1016/j.isci.2025.114128

Dirksen, P., Assié, A., Zimmermann, J., Zhang, F., Tietje, A. M., Marsh, S. A., et al. (2020). CeMbio - The Caenorhabditis elegans microbiome resource. G3: Genes, Genomes, Genetics 10, 3025–3039. doi: 10.1534/g3.120.401309

Dirksen, P., Marsh, S. A., Braker, I., Heitland, N., Wagner, S., Nakad, R., et al. (2016). The native microbiome of the nematode *Caenorhabditis elegans*: gateway to a new host-microbiome model. BMC Biol. 14, 1–16. doi: 10.1186/s12915-016-0258-1

Douglas, A. E. (2019). Simple animal models for microbiome research. Nat. Rev. Microbiol. 17, 764–775. doi: 10.1038/s41579-019-0242-1

Ezcurra, M., Benedetto, A., Sornda, T., Gilliat, A. F., Au, C., Zhang, Q., et al. (2018). C. elegans Eats Its Own Intestine to Make Yolk Leading to Multiple Senescent Pathologies. Current Biology. doi: 10.1016/j.cub.2018.06.035

Fernando, W. M. A. D. B., Martins, I. J., Morici, M., Bharadwaj, P., Rainey-Smith, S. R., Lim, W. L. F., et al. (2020). Sodium butyrate reduces brain amyloid-β levels and improves cognitive memory performance in an Alzheimer’s disease transgenic mouse model at an early disease stage. Journal of Alzheimer’s Disease 74, 91–99. doi: 10.3233/JAD-190120

Foster, S. G., Mathew, S., Labarre, A., Parker, J. A., Tompkins, T. A., and Binda, S. (2024). *Lacticaseibacillus rhamnosus* HA-114 and *Bacillus subtilis* R0179 Prolong Lifespan and Mitigate Amyloid-β Toxicity in *C. elegans* via Distinct Mechanisms. Journal of Alzheimer’s Disease 101, 49–60. doi: 10.3233/JAD-230948

Fujisaka, S., Watanabe, Y., and Tobe, K. (2023). The gut microbiome: a core regulator of metabolism. Journal of Endocrinology 256. doi: 10.1530/JOE-22-0111

Gallrein, C., Iburg, M., Michelberger, T., Koçak, A., Puchkov, D., Liu, F., et al. (2021). Novel amyloid-beta pathology C. elegans model reveals distinct neurons as seeds of pathogenicity. Prog. Neurobiol. 198, 101907. doi: 10.1016/j.pneurobio.2020.101907

Ghosh, T. S., Shanahan, F., and O’Toole, P. W. (2022). The gut microbiome as a modulator of healthy ageing. Nat. Rev. Gastroenterol. Hepatol. doi: 10.1038/s41575-022-00605-x

Gonzalez, X., and Irazoqui, J. E. (2024). Distinct members of the C. elegans CeMbio reference microbiota exert cryptic virulence that is masked by host defense. Mol. Microbiol. 122, 387. doi: 10.1111/MMI.15258

Hampel, H., Hardy, J., Blennow, K., Chen, C., Perry, G., Kim, S. H., et al. (2021). The Amyloid-β Pathway in Alzheimer’s Disease. Mol. Psychiatry 26, 5481. doi: 10.1038/S41380-021-01249-0

Harach, T., Marungruang, N., Duthilleul, N., Cheatham, V., Mc Coy, K. D., Frisoni, G., et al. (2017). Reduction of Abeta amyloid pathology in APPPS1 transgenic mice in the absence of gut microbiota. Sci. Rep. 7. doi: 10.1038/srep41802

Holdorf, A. D., Higgins, D. P., Hart, A. C., Boag, P. R., Pazour, G. J., Walhout, A. J. M., et al. (2020). WormCat: An Online Tool for Annotation and Visualization of *Caenorhabditis elegans* Genome-Scale Data. Genetics 214, 279–294. doi: 10.1534/genetics.119.302919

Hou, K., Wu, Z.-X., Chen, X.-Y., Wang, J.-Q., Zhang, D., Xiao, C., et al. (2022). Microbiota in health and diseases. Signal Transduct. Target. Ther. 7, 135. doi: 10.1038/s41392-022-00974-4

Javed, I., Zhang, Z., Adamcik, J., Andrikopoulos, N., Li, Y., Otzen, D. E., et al. (2020). Accelerated Amyloid Beta Pathogenesis by Bacterial Amyloid FapC. Advanced Science 7, 2001299. doi: 10.1002/ADVS.202001299

Jiang, Y., Li, K., Li, X., Xu, L., and Yang, Z. (2021). Sodium butyrate ameliorates the impairment of synaptic plasticity by inhibiting the neuroinflammation in 5XFAD mice. Chem. Biol. Interact. 341, 109452. doi: 10.1016/J.CBI.2021.109452

Kim, G. H., Kim, B. R., Yoon, H. J., and Jeong, J. H. (2024). Alterations in Gut Microbiota and Their Correlation with Brain Beta-Amyloid Burden Measured by 18F-Florbetaben PET in Mild Cognitive Impairment Due to Alzheimer’s Disease. Journal of Clinical Medicine 2024, *Vol. 13, Page* 1944 13, 1944. doi: 10.3390/JCM13071944

Komura, T., Aoki, M., Kotoura, S., and Nishikawa, Y. (2022). Protective effect of Lactococcus laudensis and Pediococcus parvulus against neuropathy due to amyloid-beta in Caenorhabditis elegans. Biomedicine & Pharmacotherapy 155, 113769. doi: 10.1016/j.biopha.2022.113769

Krautkramer, K. A., Fan, J., and Bäckhed, F. (2021). Gut microbial metabolites as multi-kingdom intermediates. Nat. Rev. Microbiol. 19, 77–94. doi: 10.1038/s41579-020-0438-4

Krishaa, L., Ng, T. K. S., Wee, H. N., and Ching, J. (2023). Gut-brain axis through the lens of gut microbiota and their relationships with Alzheimer’s disease pathology: Review and recommendations. Mech. Ageing Dev. 211, 111787. doi: 10.1016/J.MAD.2023.111787

Kumari, S., Desai, V., Sivakumar, S., Sikri, K., and Kumar, M. (2025). Association between gut microbial dysbiosis and Alzheimer’s disease: an umbrella review. npj Dementia 1, 41. doi: 10.1038/s44400-025-00048-6

Kundu, P., Blacher, E., Elinav, E., and Pettersson, S. (2017). Our Gut Microbiome: The Evolving Inner Self. Cell 171, 1481–1493. doi: 10.1016/j.cell.2017.11.024

Lam, A. B., Kervin, K., and Tanis, J. E. (2021). Vitamin B12 impacts amyloid beta-induced proteotoxicity by regulating the methionine/S-adenosylmethionine cycle. Cell Rep. 36, 109753. doi: 10.1016/J.CELREP.2021.109753

Lapierre, L. R., De Magalhaes Filho, C. D., McQuary, P. R., Chu, C.-C., Visvikis, O., Chang, J. T., et al. (2013). The TFEB orthologue HLH-30 regulates autophagy and modulates longevity in Caenorhabditis elegans. Nat. Commun. 4, 2267. doi: 10.1038/ncomms3267

Lin, H., Zhang, C., Gao, Y., Zhou, Y., Ma, B., Jiang, J., et al. (2024). HLH-30/TFEB modulates autophagy to improve proteostasis in Aβ transgenic Caenorhabditis elegans. Front. Pharmacol. Volume 15-2024. Available at: https://www.frontiersin.org/journals/pharmacology/articles/10.3389/fphar.2024.1433030

Lundmark, K., Westermark, G. T., Olsén, A., and Westermark, P. (2005). Protein fibrils in nature can enhance amyloid protein A amyloidosis in mice: Cross-seeding as a disease mechanism. Proc. Natl. Acad. Sci. U. S. A. 102, 6098–6102. doi: 10.1073/PNAS.0501814102/ASSET/42AD8015-22B2-429D-9495-6DCE8F7BA9DF/ASSETS/GRAPHIC/ZPQ0160579840002.JPEG

Martina, J. A., Diab, H. I., Brady, O. A., and Puertollano, R. (2016). TFEB and TFE 3 are novel components of the integrated stress response. EMBO J. 35, 479–495. doi: 10.15252/embj.201593428

McColl, G., Roberts, B. R., Pukala, T. L., Kenche, V. B., Roberts, C. M., Link, C. D., et al. (2012). Utility of an improved model of amyloid-beta (Aβ1-42) toxicity in Caenorhabditis elegansfor drug screening for Alzheimer’s disease. Mol. Neurodegener. 7, 57. doi: 10.1186/1750-1326-7-57

Mezö, C., Dokalis, N., Mossad, O., Staszewski, O., Neuber, J., Yilmaz, B., et al. (2020). Different effects of constitutive and induced microbiota modulation on microglia in a mouse model of Alzheimer’s disease. Acta Neuropathol. Commun. 8, 119. doi: 10.1186/S40478-020-00988-5

Minter, M. R., Zhang, C., Leone, V., Ringus, D. L., Zhang, X., Oyler-Castrillo, P., et al. (2016). Antibiotic-induced perturbations in gut microbial diversity influences neuro-inflammation and amyloidosis in a murine model of Alzheimer’s disease. Sci. Rep. 6, 1–12. doi: 10.1038/srep30028

Nagpal, R., Mainali, R., Ahmadi, S., Wang, S., Singh, R., Kavanagh, K., et al. (2018). Gut microbiome and aging: Physiological and mechanistic insights. Nutr. Healthy Aging 4, 267–285. doi: 10.3233/NHA-170030

O’Rourke, E. J., and Ruvkun, G. (2013). MXL-3 and HLH-30 transcriptionally link lipolysis and autophagy to nutrient availability. Nat. Cell Biol. 15, 668–676. doi: 10.1038/ncb2741

Oso, T. A., Okesanya, O. J., Adebayo, U. O., Obadeyi, K. B., Ayelaagbe, O. B., Talabi, O. A., et al. (2026). Microbiome alterations in Alzheimer’s disease: A systematic review of current evidence and global perspectives. J. Alzheimers Dis. Rep. 10. doi: 10.1177/25424823261436287

Pastore, N., Brady, O. A., Diab, H. I., Martina, J. A., Sun, L., Huynh, T., et al. (2016). TFEB and TFE3 cooperate in the regulation of the innate immune response in activated macrophages. Autophagy 12, 1240–1258. doi: 10.1080/15548627.2016.1179405

Rajamohamedsait, H. B., and Sigurdsson, E. M. (2012). “Histological Staining of Amyloid and Pre-amyloid Peptides and Proteins in Mouse Tissue,” in *Amyloid Proteins: Methods and Protocols*, eds. E. M. Sigurdsson, M. Calero, and M. Gasset (Totowa, NJ: Humana Press), 411–424. doi: 10.1007/978-1-61779-551-0_28

Ronan, V., Yeasin, R., and Claud, E. C. (2021). Childhood Development and the Microbiome—The Intestinal Microbiota in Maintenance of Health and Development of Disease During Childhood Development. Gastroenterology 160, 495–506. doi: 10.1053/j.gastro.2020.08.065

Salminen, S., Collado, M. C., Endo, A., Hill, C., Lebeer, S., Quigley, E. M. M., et al. (2021). The International Scientific Association of Probiotics and Prebiotics (ISAPP) consensus statement on the definition and scope of postbiotics. Nat. Rev. Gastroenterol. Hepatol. 18, 649–667. doi: 10.1038/s41575-021-00440-6

Settembre, C., De Cegli, R., Mansueto, G., Saha, P. K., Vetrini, F., Visvikis, O., et al. (2013). TFEB controls cellular lipid metabolism through a starvation-induced autoregulatory loop. Nat. Cell Biol. 15, 647–658. doi: 10.1038/ncb2718

Sommer, F., and Bäckhed, F. (2013). The gut microbiota–masters of host development and physiology. Nat. Rev. Microbiol. 11, 227–238. doi: 10.1038/nrmicro2974

Visvikis, O., Ihuegbu, N., Labed, S. A., Luhachack, L. G., Alves, A.-M. F., Wollenberg, A. C., et al. (2014). Innate Host Defense Requires TFEB-Mediated Transcription of Cytoprotective and Antimicrobial Genes. Immunity 40, 896–909. doi: 10.1016/j.immuni.2014.05.002

Vogt, N. M., Kerby, R. L., Dill-McFarland, K. A., Harding, S. J., Merluzzi, A. P., Johnson, S. C., et al. (2017). Gut microbiome alterations in Alzheimer’s disease. Sci. Rep. 7, 13537. doi: 10.1038/s41598-017-13601-y

Walker, A., Bhargava, R., Vaziriyan-Sani, A., Brust, A., and Czyz, D. (2022). Quantification of Bacterial Loads in Caenorhabditis elegans. Bio. Protoc. 12. doi: 10.21769/BioProtoc.4291

Walker, A. C., Bhargava, R., Bucher, M. J., Argote, Y. M., Brust, A. S., and Czyż, D. M. (2024). Identification of proteotoxic and proteoprotective bacteria that non-specifically affect proteins associated with neurodegenerative diseases. iScience 27, 110828. doi: 10.1016/J.ISCI.2024.110828

Wasén, C., Beauchamp, L. C., Vincentini, J., Li, S., LeServe, D. S., Gauthier, C., et al. (2024). Bacteroidota inhibit microglia clearance of amyloid-beta and promote plaque deposition in Alzheimer’s disease mouse models. Nature Communications 2024 15:1 15, 3872-. doi: 10.1038/s41467-024-47683-w

Xiao, Q., Yan, P., Ma, X., Liu, H., Perez, R., Zhu, A., et al. (2015). Neuronal-Targeted TFEB Accelerates Lysosomal Degradation of APP, Reducing Aβ Generation and Amyloid Plaque Pathogenesis. Journal of Neuroscience 35, 12137–12151. doi: 10.1523/JNEUROSCI.0705-15.2015

Zhang, F., Weckhorst, J. L., Assié, A., Hosea, C., Ayoub, C. A., Khodakova, A. S., et al. (2021). Natural genetic variation drives microbiome selection in the Caenorhabditis elegans gut. Current Biology 31, 2603–2618.e9. doi: 10.1016/j.cub.2021.04.046

